# Modulation of Tumor Hypoxia Improves Response to ^90^Y Microsphere Therapy in Hepatocellular Carcinoma

**DOI:** 10.64898/2026.12.14.773989

**Authors:** Anushka Sinha, Neetu Singh, Esther Need, Alex Shelton, Sixiang Shi, Shreya Goel

**Author notes:** Correspondence to: Shreya Goel and Sixiang Shi.

## Abstract

Hepatocellular carcinoma (HCC) is the third leading cause of global cancer mortality, with US incidence rates tripling over the last four decades. Transarterial radioembolization (TARE) with yttrium-90 (^90^Y) microspheres is an effective locoregional treatment for patients with intermediate or advanced stage (BCLC B or C) disease who cannot undergo curative-intent resection, ablation, or transplantation. Yet, durable outcomes remain rare. Here we demonstrate that hypoxia is a critical unaddressed driver of TARE resistance and can be pharmacologically targeted by inhibiting mitochondrial complex III using the FDA-approved drug atovaquone (AVO). Functional studies demonstrated that AVO suppresses mitochondrial respiration in HCC cell lines, while combination treatment with AVO and ^90^Y-microspheres produced greater antitumor activity than either monotherapy alone in preclinical xenograft models. The enhanced tumor control was accompanied by increased tumor necrosis and radiation-induced DNA damage without significant systemic toxicity. Collectively, these findings support mitochondrial OXPHOS inhibition as a novel strategy to improve ^90^Y-TARE efficacy and provide a solid foundation for further investigation into metabolic reprogramming in HCC.

## INTRODUCTION

Hepatocellular carcinoma (HCC) is the most prevalent primary liver malignancy, ranking as the fifth most diagnosed cancer globally [1] and the third leading cause of cancer-related deaths [2]. The United States has seen an exponential growth in HCC incidence in recent decades, and it is now considered the fastest-growing cancer in the country [3]. Besides genetic causes, HCC is driven increasingly by alcohol-associated liver disease (ALD) and metabolic dysfunction–associated steatotic liver disease (MASLD), with mortality projected to keep rising till 2040 [3]. Despite multiple interventions, HCC has a poor overall five-year survival of 15-20% [1], and evidence suggests that the disease is often diagnosed beyond the point of curative intervention [1], [3]. HCC is often diagnosed along with chronic liver disease and cirrhosis, and only a minority of patients are eligible for surgical resection or transplantation. Systemic and locoregional therapies are administered at intermediate or advanced stages, yet none have shown sufficient efficacy for durable treatment response [4]. The FDA-approved drug Sorafenib has long been used as a first-line oral kinase inhibitor, producing benefits in only a small fraction of patients who eventually develop resistance within months. Transarterial Chemoembolization (TACE) offers a modest 20-25% increase in two-year survival but at the cost of significant toxicity and eventual drug resistance [2].

Transarterial radioembolization (TARE) with yttrium-90 (^90^Y) microspheres (t_1/2_ = 2.67 days, linear energy transfer (LET): 0.2keV/µm, tissue range: 2.5-11 mm) has emerged as an effective locoregional alternative for patients with intermediate or advanced stage (BCLC B or C) disease who are not eligible for curative-intent resection, ablation, or transplantation [1], [4]. ^90^Y-TARE delivers tumoricidal β-radiation through the hepatic artery which is responsible for about 90% of the HCC blood supply. As normal liver parenchyma received 70% of its supply from the portal venous system, ^90^Y microspheres infused into the hepatic artery are preferentially deposited within the tumor-supplying vessels, delivering spatially targeted irradiation [5]. High-dose β-radiation emitted from the microspheres selectively induces single and double-stranded DNA breaks and tumor cell apoptosis while reducing the relative toxicity to surrounding hepatic cells [6], [7], [8]. Personalized dosimetry has significantly advanced the treatment planning, resulting in higher tumor-absorbed doses and consequently better response rates in patients. One example is the DOSESPHERE-01 trial where a targeting dose of ≥ 205 Gy doubled the objective response compared to standard dosimetry in advanced HCC [9]. While beneficial in a large fraction of patients, ^90^Y-TARE only reduces the tumor burden with partial disease control, rather than longer-term cure which leads to residual viable tumor, local recurrence, and further treatment resistance [1].

HCC is characteristically hypoxic, and tumor hypoxia is associated with aggressive biology and poor outcomes [10]. In particular, hypoxia has been established as a primary contributor to resistance to external radiotherapy [11], [12]. The rapid growth and disorganized vasculature characterizing the tumor microenvironment coupled with rapid oxygen consumption and dysregulated hypoxic program deplete oxygen in the TME [13], [14], [15]. Molecular oxygen is one of the most powerful radiosensitizers known and stabilizes the DNA breaks caused due to ionizing radiation. This oxygen-dependent radiosensitivity depends largely on the LET of the radiation and low LET radiation like X-rays typically produce sparse, chemically simple DNA breaks. This damage can be either repaired by thiols or stabilized by molecular oxygen. Hypoxic cells require 2-3 times higher radiation dose compared to well-oxygenated cells for equivalent lethality [16], [17], and thus, hypoxia alleviation has been extensively researched as an effective strategy to overcome tumor radioresistance to external radiotherapy [18][19]. As ^90^Y is a low LET β-particle emitter, we hypothesize that targeting hypoxia in HCC can enhance ^90^Y-TARE responses in HCC.

Although most cancer types favor aerobic glycolysis, HCC, due to its metabolic heterogeneity, remains largely dependent on mitochondrial oxidative phosphorylation (OXPHOS) for biosynthesis, redox balance and bioenergetics [20]. OXPHOS inhibition has been successfully applied to alleviate hypoxia across a number of solid tumors in both preclinical and clinical studies. Our transcriptomic analysis indicates that complex III in the mitochondrial electron transport chain (ETC) is upregulated in HCC and overexpression of complex III associated genes is associated with reduced overall survival. Atovaquone (AVO), an FDA-approved drug used for the treatment of malaria and pneumocystis pneumonia inhibits complex III by acting as a ubiquinone analog [21]. AVO competitively binds the ubiquinone binding pocket of the cytochrome B subunit, thereby blocking the electron transfer [22]. Prior studies, including those from our group, have shown that this mitochondrial blocking produces a rapid reduction in cellular oxygen consumption, alleviating hypoxia (Fig. 1) and thereby sensitizing solid tumors to X-ray radiotherapy without off-target toxicity [15], [23]. AVO is well-tolerated across adult and pediatric populations [15], [24]. Thus, we reasoned that AVO could be a game-changing strategy to enhance effectiveness of ^90^Y-microparticle therapy in HCC without dose-escalation or added toxicity.

**Fig 1:**
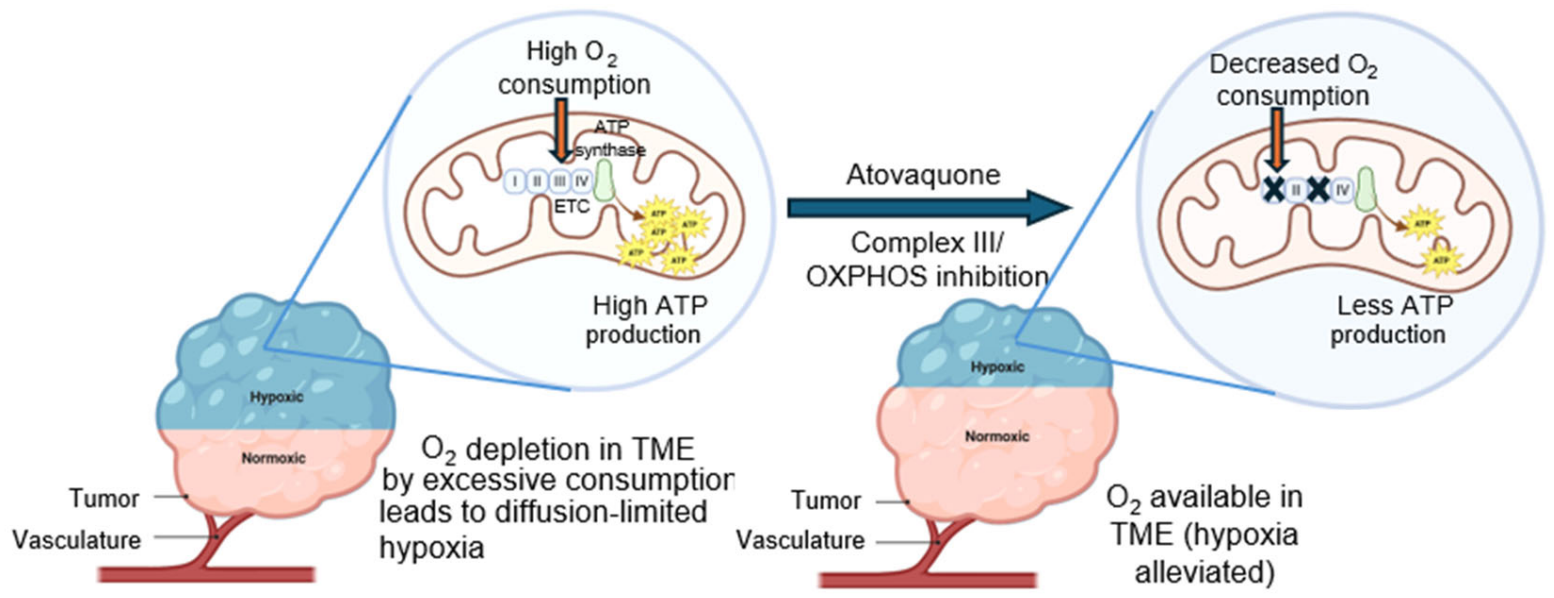
Schematic for cellular and TME changes post-treatment

Overall, in this report, we demonstrate for the first time that hypoxia in HCC is pharmacologically modifiable using a well-tolerated complex III inhibitor and that hypoxia alleviation in HCC xenografts overcomes radioresistance to enhance ^90^Y microsphere efficacy, achieving superior tumor control and survival without toxic side-effects. This study uncovers a novel mechanism of radioresistance in β-particle radiotherapy which may be applicable to other β radiopharmaceutical therapies. To the best of our knowledge, this is one of the first investigations exploring biological modulation of ^90^Y-TARE where the field predominantly focuses on optimizing radiation responses via dosimetry planning and administration [25], [26]. Finally, as AVO is already clinically approved with decades long safety profile, these studies can support the translation of AVO as a radiosensitizer for ^90^Y-TARE for HCC patients in the near future.

## METHODS

### Materials and Compounds

HepG2 and Hep3B cell lines were obtained from American Type Cell Culture (ATCC). AVO was obtained from Thermo Fisher Scientific. Dulbecco’s Modified Eagle Medium (DMEM) for HepG2 and Eagle’s Minimum Essential Medium (EMEM) for Hep3B were obtained from ATCC, fetal bovine serum (FBS) and penicillin-streptomycin from GenClone. Bovine serum albumin (BSA) was obtained from Sigma-Aldrich. Matrigel was obtained from Huntsman Cancer Institute Preclinical Cancer Models (PCM). Pimonidazole hydrochloride and Red 549 monoclonal antibody (mAb) kit was obtained from Hypoxyprobe Inc. Histone H2AX antibody (NB100-384) was purchased from Novus Biologicals and secondary antibody Donkey Anti-Rabbit IgG (H+L) Dylight594 (SA5-10040) from Invitrogen. The 2,5-diphenyltetrazolium bromide (MTT) assay (M6494) was purchased from Thermo Fisher Scientific.

### Bioinformatical analysis

We accessed all the data from the Human Protein Atlas proteinatlas.org [27]. From the available datasets, the patients were sorted based on sex and cancer stages to plot the number of days they survived. Male and female survival were plotted separately based on the 4 stages. The RNA transcripts and protein expression profiles were also obtained similarly by sorting the tumor and non-tumor datasets for both the genes. The samples were divided into high expression and low expression depending on the RNA expression cutoff: 253.09 for UQCRH and 147.75 for UQCRFS1 gene.

### Cell Viability assay

To determine the cytotoxicity of AVO, an MTT assay was carried out in the human liver cancer cell lines HepG2 and Hep3B. The cells were seeded at a density of 5000 cells per well with their respective growth media in a TC-treated 96-well plate. After 24 hours incubation at 37^o^C and 5% CO_2_, the cells were treated with varying concentrations of AVO (5, 10, 20, 50, 100, 200, and 500 μM) in 100 μl of culture medium for 72 hours, with each concentration tested in six replicates. Following the incubation, 10% of 12 mM MTT was added to each well and incubated for 4 hours under similar conditions. The media was removed and 50 μL DMSO was added in each well to dissolve the formazan, followed by a 10 min incubation. Finally, the absorbance was determined at 540 nm using a microplate reader (Cytation 3, BioTek, USA). Cell viability was calculated using the following equation

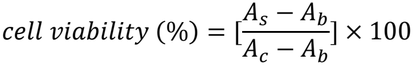

where, A_s_ = absorbance of the experimental well

A_b_ = blank well absorbance (only media)

A_c_ = control well absorbance (only cells)

The EC_50_ was calculated using GraphPad Prism via a non-linear curve fit of log(inhibitor) vs response - variable slope (four parameters).

### Seahorse experiments

Real-time oxygen consumption rate (OCR) and extracellular acidification rate (ECAR) values were measured for HepG2 and Hep3B after AVO treatment using the Seahorse XFPro Analyzer (Agilent). The cells were seeded in the Seahorse XF Pro cell culture microplate at a density of 5000 cells/well for HepG2 and 10,000 cells/well for the Hep3B cell lines and cultured at 37°C with 5% CO_2_ in their respective growth media for 24 hours to allow attachment. Following this, the cells were treated with varying concentrations of AVO (5µM for Hep3B and 5µM, 10µM for HepG2) for 24 hours, with DMSO-treated control groups processed in parallel. OCR measurements were taken in XF assay medium containing 10 mM glucose. Cells are then stimulated with 2 µM oligomycin, 1 µM FCCP, and 0.5 µM rotenone/antimycin A sequentially for OCR measurement. The ECAR values were also recorded under the same conditions. Measurements were normalized cell numbers, counted by adding 2 μM Hoechst 33342.

### Animal models

For all in vivo experiments, 6-8-week-old female athymic nude mice were used, obtained from Charles River Laboratories. 2 x 10^6^ HepG2 cells (in phosphate-buffered saline: Matrigel = 1:1) were implanted subcutaneously on right flank of the nude mice and were regularly monitored for tumor growth. Tumors were measured with calipers. At a tumor volume of around 60-100mm^3^, the mice were randomized into 4 groups (n = 3/group) for the following treatments: (1) control (PBS only), (2) AVO, (3) ^90^Y microspheres from Sirtex (50 µCi intratumorally; specific activity 68 Bq/sphere at the time of calibration) and, (4) AVO + ^90^Y microspheres injection. AVO was administered via oral gavage, at a concentration of 50mg kg^-1^ per day over a period of 5 days. In combination group, ^90^Y microspheres (50 µCi) were injected on Day 6, one day after the AVO dosing.

Mice were regularly monitored after treatment until the endpoints with weights and tumor volumes recorded. Volume was calculated using the formula [*V* = (*W*^2^ × *L*)/2], where W is the width and L is the length of the tumor. The mice were euthanized when the tumor size crossed about 1000 mm^3^, or if the body weight dropped by more than 20% relative to baseline or if the mice seemed to be lethargic or in poor body condition. The mice were intraperitoneally injected with pimonidazole hydrochloride (60 mg kg^− 1^) 1 hour before being sacrificed and tumors and other organs were collected and frozen in optimal cutting temperature (OCT; Fisher HealthCare, USA) at −80°C for histological studies. All animal experiments were conducted in accordance with the approved protocol by the Institutional Animal Care and Use Committee at the University of Utah.

### Histological analysis

For histological evaluation of the tissues, the OCT cassettes were cryo-sectioned into 5 μm-thick sections (ARUP Laboratories, University of Utah) and stored at −80°C to be subsequently used for immunofluorescence and H&E staining. At least three separate regions were imaged per tissue for all histological experiments. For H&E, the slides were imaged using the Olympus biological microscope (Olympus BX41) at 40x resolution and the images were processed using AmScope software. For immunofluorescence, the sections were fixed with cold 4% paraformaldehyde (PFA) for 10 mins, washed with PBS twice and then incubated in blocking buffer (5% BSA in PBS supplemented with 0.1% Tween 20) for 1 hour. For γ-H2AX staining, the sectioned tissues were incubated overnight at 4°C with primary rabbit γ-H2AX (1:100, diluted in blocking buffer). Following this, the tissues were washed twice in PBS and incubated with secondary antibody (Dylight594 Donkey Anti-Rabbit IgG (H+L) (1:200, diluted in blocking buffer) for 1 hour at room temperature. For pimonidazole staining, the tissues were incubated with Red 549 dye mAb (1:100, diluted in blocking buffer) overnight at 4°C, followed by washing twice with PBS. After washing twice in PBS, the tissues were stained with 4′,6-diamidino-2-phenylindole (DAPI; 1 μg/ml) for 10 min, followed by mounting buffer. The slides were protected from light and stored at 4°C. The confocal laser scanning microscope (CLSM, Leica, SP8) was used to acquire immunofluorescence images.

### Statistical analysis

All the data are represented by at least three biological and technical replicates. The statistical analyses were conducted using the GraphPad Prism 10 software (GraphPad Software Inc.). The data were analyzed using unpaired two-tailed *t* tests, two-way ANOVAs and non-linear regression analysis. Statistical significance between the groups: \**p<*0.05, \*\**p<*0.01, \*\*\**p<*0.001, \*\*\*\**p<*0.0001.

## RESULTS

### Mitochondrial ETC Complex III genes are upregulated in hepatocellular carcinoma and associated with worse overall survival

Analysis of patient Kaplan-Meier datasets accessed from the Human Protein Atlas demonstrated significantly worse overall survival in females compared to male patients across all HCC stages (Fig. 2A; log-rank *p* = 0.0022 and 0.0056, respectively), with a median survival of 1200 days in males and 315 days in females at stage 4. The log-rank p value is used to show a statistically significant difference between the survival experiences of two or more groups over the entire follow-up period. These data support the need for improved therapeutic strategies for advanced and refractory HCC.

**Fig 2.**
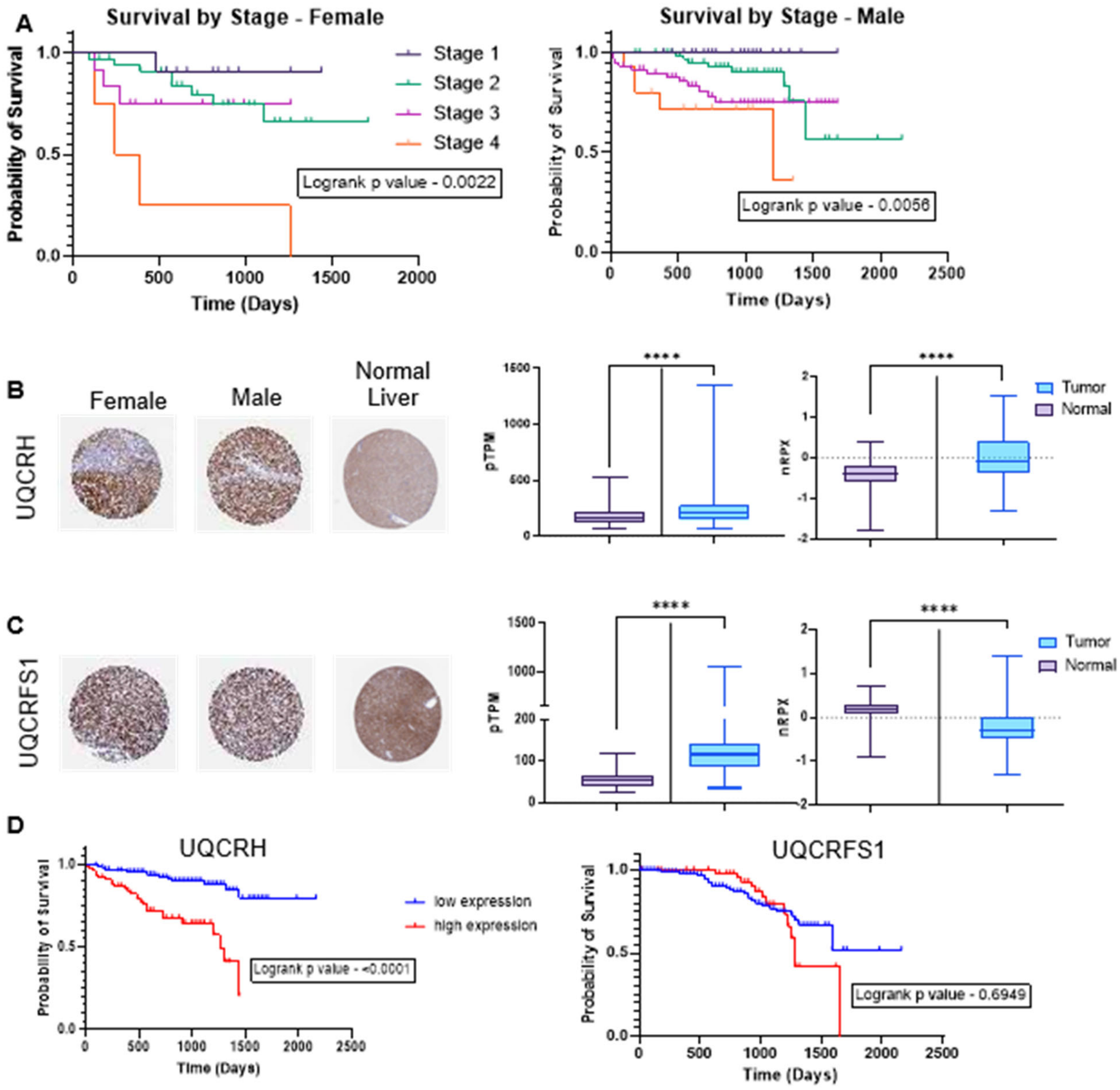
**(A)** Overall survival by stage and sex. Females show poor survival than males across all stages. **(B, C)** RNA transcripts per million (TPM) and relative protein expression (RPX) for two representative mitochondrial complex III genes **(B)** UQCRH and **(C)** UQCRFS1 with representative histopathological data of female, male and normal liver. **(D)** Probability of survival in HCC patients with high and low expression of UQCRH and UQCRFS1. Data accessed from The Human Protein Atlas.

Given the central role of mitochondrial OXPHOS in regulating cellular oxygen consumption in HCC [28], we further investigated the clinical relevance of the mitochondrial complex III related gene expression as a potential therapeutic target in HCC with a particular focus on UQCRFS1 and UQCRH. UQCRH (ubiquinol-cytochrome c reductase hinge protein) and UQCRFS1 (Rieske iron-sulfur protein, RISP) are essential components of the mitochondrial Complex III, playing a key role in the electron transport chain that couples oxidative metabolism to ATP production and reactive oxygen species (ROS) generation. Both proteins have been implicated in cancer progression through their roles in mitochondrial respiration, ROS signaling, and hypoxia-associated pathways [29], [30]. AVO binds to ubiquinol oxidation (Q_0_) pocket of Complex III, directly interacting with the Rieske iron-sulfur protein, which is encoded by UQCRFS1. Additionally, UQCRH is required for complex III assembly and turnover downstream of UQCRFS1-mediated electron transfer [29], [31]. Transcriptomic analysis showed that UQCRH expression, both RNA transcripts and relative protein expression (Fig. 2B) was significantly higher in HCC tumors relative to normal liver, as was also shown by the corresponding protein histological staining of male and female HCC tissues vs normal liver tissues. Similarly, UQCRFS1 was markedly overexpressed (both the amount of RNA transcripts and relative protein expression in HCC tumors compared with normal controls (Fig. 2C).

Kaplan-Meyer survival analyses were performed based on gene expression to evaluate the prognostic significance of these 2 genes. It was observed that high expression of UQCRH is associated with significantly poorer overall survival compared with those with low expression (p < 0.0001; Fig. 2D left) confirming its association with aggressive disease progression and poor clinical outcomes. Higher expression of UQCRFS1 was also associated with worse overall survival, although the difference between low and high expression groups was not found to be statistically significant. (p>0.05, Fig. 2D right), suggesting that although it is highly expressed in HCC, its prognostic value may be more context dependent. Collectively, these results demonstrate mitochondrial complex III as a clinically relevant therapeutic target in HCC.

### AVO effectively inhibits mitochondrial respiration via Complex III in HepG2 and Hep3B cells

We evaluated dose-dependent viability of both HepG2 and Hep3B cell lines in response to AVO. We selected these cell lines as these are well-characterized in literature for both in vitro and in vivo studies. Importantly, they represent distinct clinical backgrounds and stages of tumor phenotypes with HepG2 representing TP53-wildtype, HBV-negative and Hep3B representing TP53-null, HBV-positive phenotypes, allowing us to evaluate the impact of AVO over a broad range [32]. MTT-based cell viability analyses yielded an EC_50_ of 10.2 μM for HepG2 (Fig. 3B) and 3.6 μM for Hep3B (Fig. 3A), respectively. To characterize the bioenergetic effect of AVO, extracellular flux analysis was performed on both cell lines. Consistent with literature, HepG2 cells had higher baseline OCR traces and were more OXPHOS-dependent than Hep3B cells. Yet, greater sensitivity of Hep3B to AVO (IC_50_ ∼ 3 µM) vs HepG2 (EC_50_ ∼ 10 µM) could be attributed to lack of p53-p21 G1/S cell-cycle checkpoint that normally halts DNA replication during nucleotide stress. On the other hand, wild type p53 in HepG2 may trigger a protective G1/S arrest and autophagy, allowing cells to survive, albeit in a quiescent state [33], [34]. Treatment at EC_50_ equivalent concentrations resulted in a significant reduction of OCR in both cell lines (Fig. 3C and D), while in HepG2, OXPHOS was disrupted at lower concentration. OXPHOS inhibition in both Hep3B and HepG2 did not induce a shift towards higher glycolysis rates, as seen with unchanged ECAR_max_ and ECAR_average_ values (Fig. 3G and H), yielding an overall reduction in ATP production, proton leak, basal and maximal respiration (Fig. 3E and F), indicating that AVO collapses mitochondrial membrane potential without causing nonspecific mitochondrial membrane damage.

**Fig 3.**
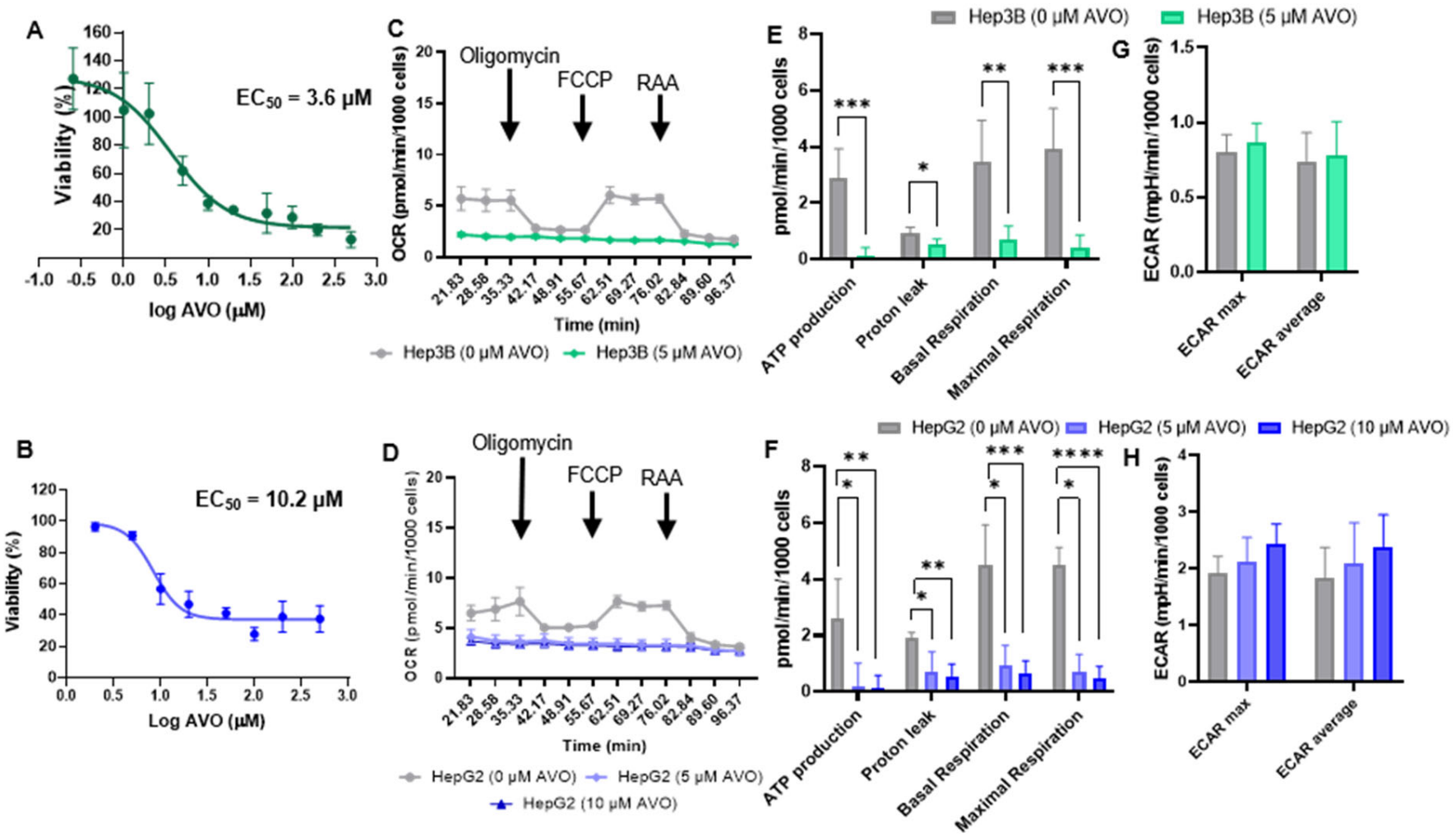
**(A-B)** MTT dose-response curves depicting the effect of AVO on viability of **(A)** Hep3B and **(B)** HepG2 cells. **(C-E)** Seahorse assay indicating significant reduction in oxygen consumption rate (OCR), and ATP production, proton leak, basal and maximal respiration in Hep3B **(C**,**E)** and HepG2 cells **(D,F). (G**,**H)** ECAR traces in both cell lines show no change. AVO doses as shown (n=5-6 replicates/dose; * p < 0.05)

### AVO enhances the sensitivity of HepG2 tumors to ^90^Y-microsphere treatment without inducing toxicity

As AVO reduced OCR and ATP production in both Hep3B and HepG2 cells at pharmacologically achievable micromolar concentrations, we next tested whether this metabolic modulation translates to effective therapeutic response in vivo. HepG2 model was selected for in vivo studies because of its higher baseline OXPHOS activity and higher tolerance to AVO monotherapy, which we reasoned would allow us to cleanly delineate the hypoxia-alleviation radiosensitization effect without confounding with single agent toxicity. Importantly, intact p53-mediated cell-cycle arrest and strong radiation-induced autophagy confer greater intrinsic radioresistance to HepG2 compared to Hep3B. Moreover, HepG2 xenografts are established in literature to be more hypoxic than Hep3B [35], [36], [37]. Once HepG2 tumors reached 60-100 mm^3^ volume, mice were randomized into one of the four treatment groups: saline, AVO only, ^90^Y microspheres only or combination, as outlined in Fig. 4A. AVO was dosed at 50 mg/kg per day for 1 week, following our previous studies [23]. A sub-therapeutic biologically effective dose of 50 µCi of ^90^Y-microspheres was selected for intratumoral administration in this study. No tumor inhibition was observed in control groups where tumors reached 10 times relative volumes within 10-13 days for all tested mice. AVO and ^90^Y-microsphere only treated groups demonstrated continuous but slowed tumor growth. In AVO treatment groups, despite overall lower tumor burdens substantial tumor ulceration was observed, necessitating study termination (Fig. 4B). Combination of AVO and ^90^Y-microspheres demonstrated significantly delayed tumor growth and extended survival (Fig. 4C). Mouse body weights were also measured, as weight changes serve as a valuable parameter for assessing treatment toxicity in vivo [29]. As shown in Fig. 4D, the body weight curves exhibited no significant changes among all treatment groups and control, suggesting that AVO, ^90^Y-microsphere, or AVO+^90^Y-microsphere combination treatments did not cause noticeable systemic toxic effects in mice for the study duration.

**Fig 4.**
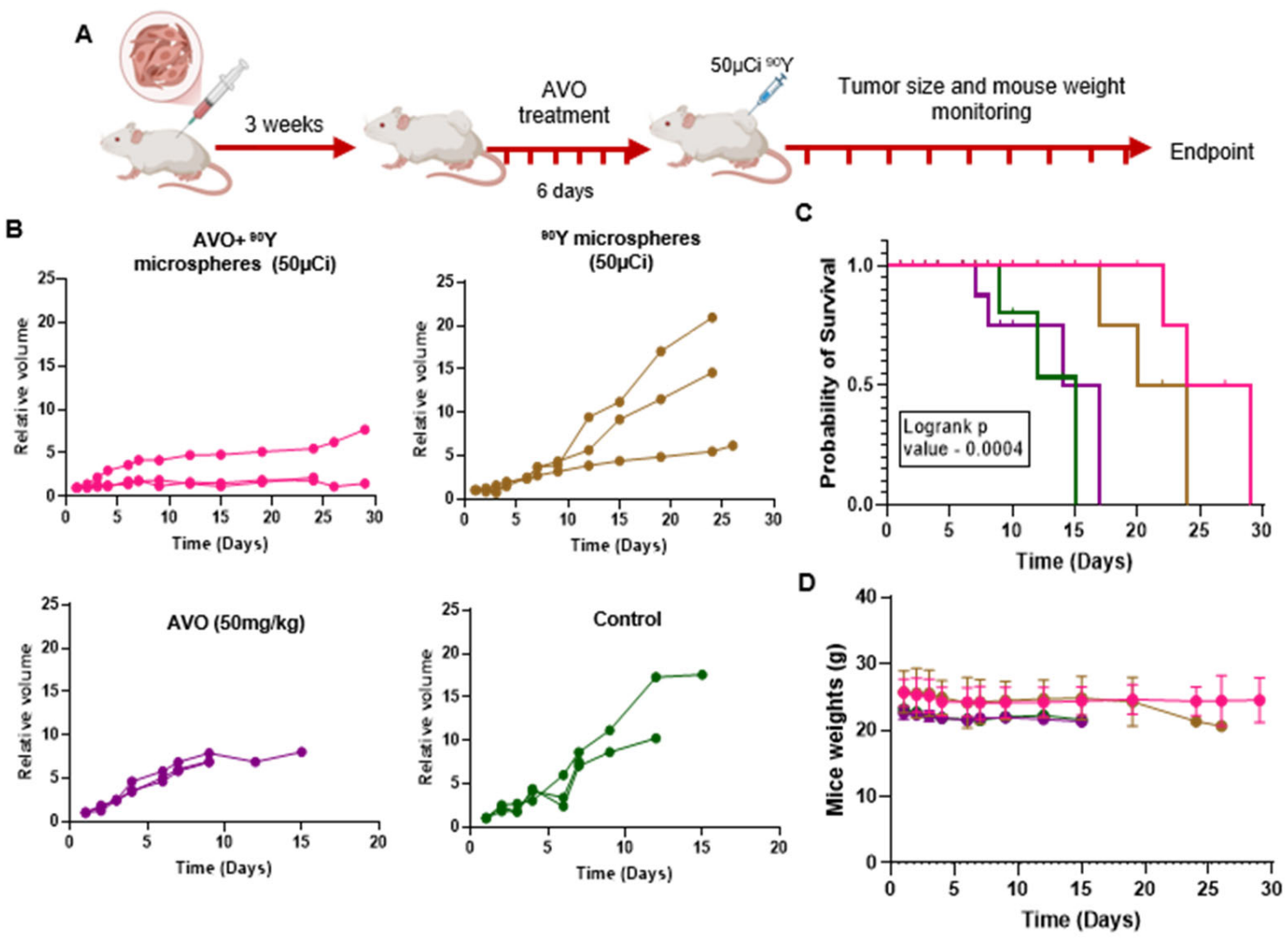
**(A)** Treatment timeline for the saline- or AVO-treated groups followed by ^90^Y microsphere injections **(B)** Relative tumor volume changes of different treatment mice up to treatment endpoints **(C)** Kaplan-Meier survival curves for all treatment groups and saline groups. (n=3/group) **(D)** Body weight curves of the saline and treated groups.

This superior therapeutic effect of the combination therapy was also demonstrated by histological analysis. The pharmacodynamic effect of AVO was confirmed by pimonidazole staining at both midpoint (2 days after stopping AVO treatment) and endpoint as well as a positive control of a non-AVO treated tumor. As seen in Fig. 5A, AVO alleviated hypoxia in tumors as seen by near zero pimonidazole staining at Day 6. However, this effect was reversible and the tumors reverted back to hypoxic phenotype by endpoint (approximately 1 week after AVO cessation), showing similar hypoxic conditions as the non-AVO treated tumors. These results are consistent with our previous observations in rhabdoid tumors [23]. H&E images (Fig. 5B) showed extensive histologic necrosis in combination-treated tumors, which was not observed in monotherapy or saline-treated groups. γ-H2AX, a biomarker of irradiation-induced DNA damage was evaluated at endpoint across all groups. As seen in Fig. 5C, combination-treated tumors depicted more obvious γ-H2AX foci when compared to ^90^Y-microsphere treatment only. AVO- and saline-treated controls demonstrated minimal DNA damage as expected.

**Fig 5.**
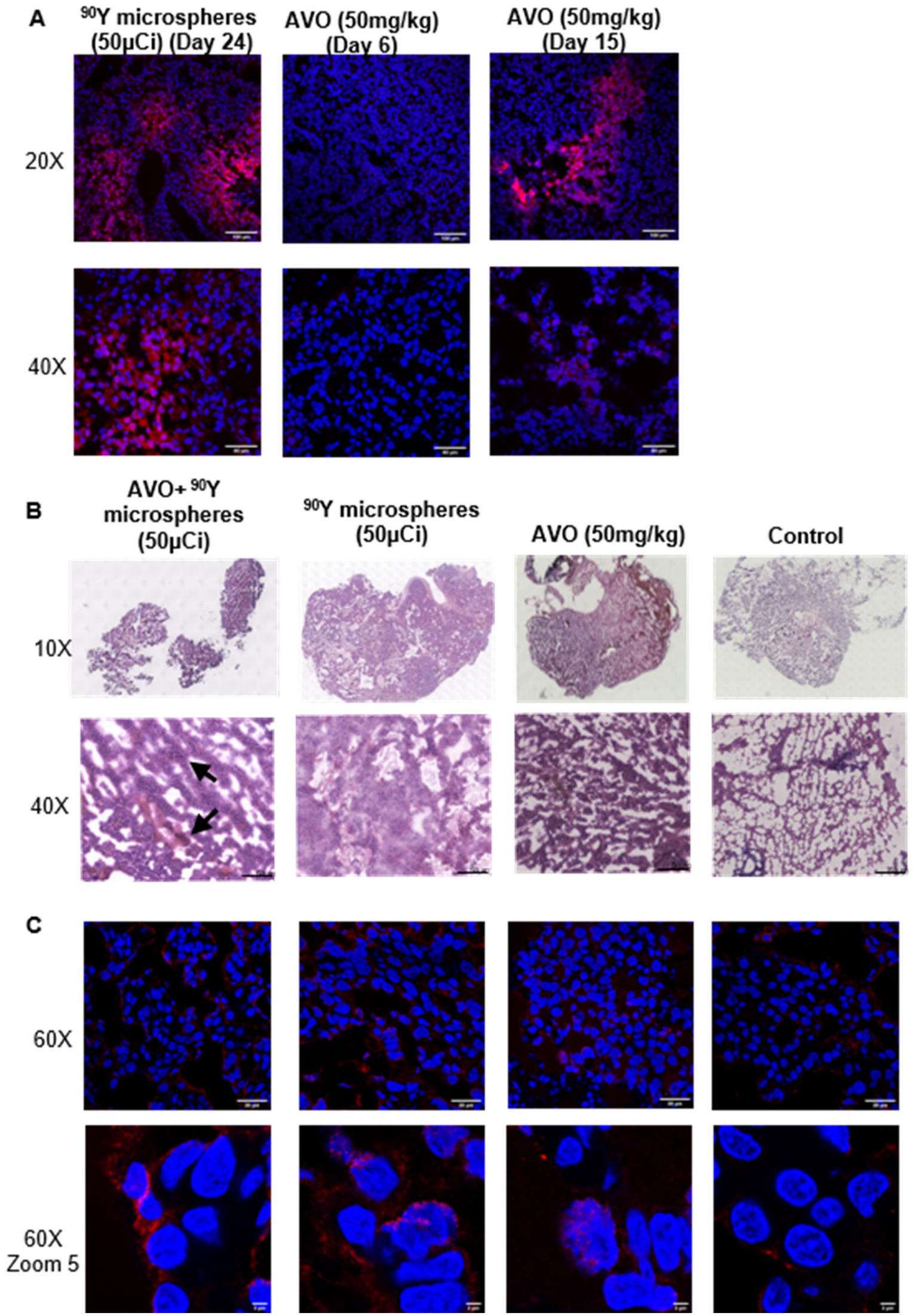
**(A)** Immunofluorescence imaging of pimonidazole staining of tumors harvested at endpoint and at day 6 (mid-treatment) for non-AVO and AVO treatment groups. **(B)** Representative H&E staining of tumor tissue sections obtained at endpoint after various treatments. **(C)** Representative γH2AX staining of tumor tissue sections obtained at endpoint after various treatments showing higher DNA damage in the radio-treated groups.

H&E staining of major organs such as kidneys, liver and muscle performed at endpoints demonstrated no detectable necrosis or morphological changes in any treatment group compared to control, indicating that all treatments were well-tolerated. (Fig. 6)

**Fig 6:**
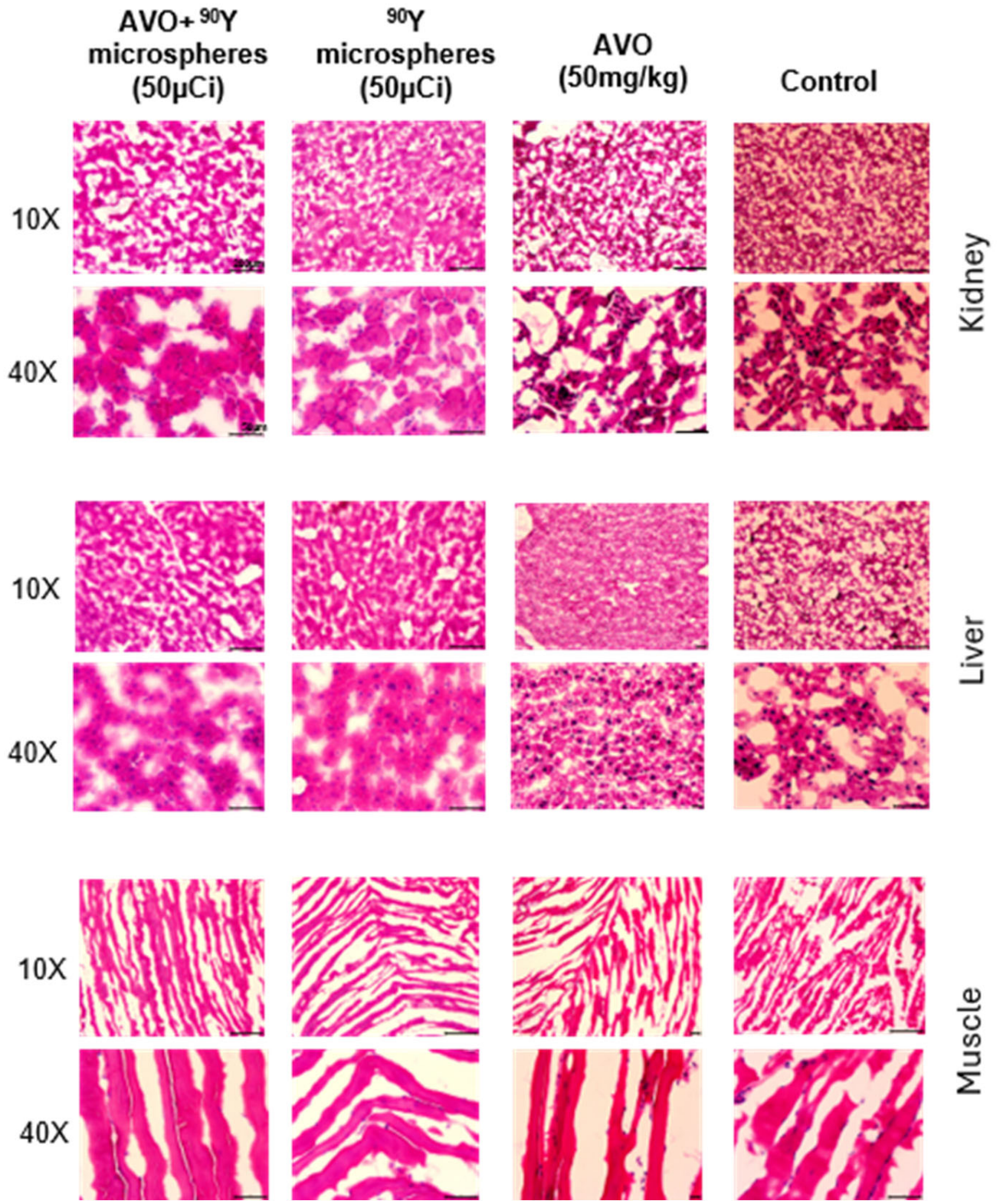
Representative H&E staining of the kidney, liver and muscle of each treatment groups.

## DISCUSSION

HCC is a highly lethal and frequently treatment-refractory malignancy [13], [14]. Although ^90^Y microsphere-based TARE can achieve meaningful tumor control in intermediate and advanced disease through selective delivery of β-particle radiation to liver tumors, durable responses are often limited by residual viable tumor cells and subsequent recurrence [1]. Current efforts to improve therapeutic effects of TARE have focused primarily on dose escalation and dosimetry optimization, often leading to high off-target toxicities. Importantly, biological modulation of radiation response has remained poorly understood or explored in HCC or TARE. While hypoxia has been identified as a primary driver of radioresistance to X-ray radiotherapy across multiple solid cancers, its relevance in TARE and other β-particles based radiopharmaceutical therapies has never been investigated. Our study identifies OXPHOS and particularly mitochondrial complex III as a clinically relevant metabolic target in HCC and successfully demonstrates that OXPHOS inhibition can serve as a novel strategy to enhance the efficacy of ^90^Y therapy through hypoxia inhibition.

AVO is an FDA-approved complex III inhibitor with a decades long established safety and toxicity profile [24]. Many groups including ours have repurposed AVO for anti-tumor applications in combination with external radiation or chemotherapy for multiple cancer types [22], [23], [38]. Consistent with our previous study, AVO inhibits OCR in HCC lines and overcomes intratumoral hypoxia at pharmacologically achievable micromolar concentrations. Although classical complex I inhibitors like metformin have been reported in HCC [39], these typically require milimolar level of drug concentration at the tumor site which is physiologically difficult to achieve with small molecule pharmacokinetics [40]. Importantly, AVO-mediated OXPHOS inhibition does not increase compensatory glycolysis, precluding concerns about potential lactic acidosis-related toxicities observed with complex I inhibitors such as IACS-010759 [41]. Given that ^90^Y TARE is already an established treatment modality in the clinic for patients with unresectable and refractory HCC, incorporating an FDA-approved radiosensitizer can provide a rapid approach to improving outcomes and clinical implementation. Drug repurposing and developing rational combinations of clinically viable therapies offer several advantages by reducing cost, time and regulatory burden associated with clinical translation. Moreover, AVO is orally bioavailable and inexpensive, which increases patient compliance and adoption.

There are some limitations to our study. In vivo experiments were conducted in subcutaneous HepG2 xenografts with intratumoral administration of ^90^Y-microspheres which do not fully recapitulate the multifocal nature of human HCC or the spatial heterogeneity in microsphere distribution and vascular coverage observed during clinical TARE. However, catheter-directed TARE in murine models remains technically challenging [42] whereas orthotopic HCC models in larger species (such as rabbits or woodchucks) require prolonged induction periods and may not consistently mirror human HCC biology [43], [44]. Future studies will focus on validating this combination strategy in more clinically representative orthotopic and transarterial models. Secondly, the selected AVO and ^90^Y-microsphere doses were guided by our prior experience and published literature [23], [45]. Ongoing experiments indicate that intratumoral activities of up to 150 µCi of ^90^Y microspheres are well tolerated in HepG2 xenografts, suggesting further opportunity for dose optimization. Finally, intratumoral dosimetry was not performed to quantify absorbed tumor doses. Because the primary objective of this proof-of-concept study was to evaluate relative radiosensitization across cohorts receiving standardized administered activities, formal dose-volume modeling was omitted from this initial investigation. Moreover, accurate microdosimetry in small murine xenografts is confounded by focal microsphere aggregation and β-particle crossfire, and thus, will be incorporated into future translational studies.

In conclusion, this proof-of-concept study demonstrates that radiation response to ^90^Y microspheres is biologically modifiable and establishes hypoxia as a key driver of radioresistance in HCC and TARE. Specifically, AVO disrupts mitochondrial fitness across HCC lines regardless of genetic and clinical phenotypes, alleviates tumor hypoxia in vivo and significantly enhances the antitumor efficacy of ^90^Y microspheres in settings where monotherapy fails to control tumor growth. Because AVO is a widely available, well-tolerated, orally bioavailable complex III inhibitor with decades of safe clinical use as an antimalarial, this combination strategy offers a readily translatable approach to overcome hypoxia-driven treatment refractoriness without compromising the established safety profile of current ^90^Y TARE treatment regimens. To our knowledge, this work represents one of the first studies to combine metabolic reprogramming with β-radiotherapy in HCC, warranting further preclinical and clinical investigation.

## ACKNOWLEDGEMENTS

This work was supported, in part, by the University of Utah School of Medicine (to S.S.), University of Utah College of Pharmacy (to S.G.), the University of Utah Immunology, Inflammation and Infectious Diseases (3i) Initiative (to S.G. and S.S.), the 5 For the Fight Fellowship (to S.G.), and the Office of the Vice President for Research Seed Grants (to S.S.). We acknowledge direct financial support from the Huntsman Cancer Center supported by the National Cancer Institute of the NIH under award number P30CA042014. We acknowledge the HSC Cell Imaging Core at the University of Utah for their assistance. The content is solely the responsibility of the authors and does not necessarily represent the official views of the NIH.

